# Mitochondrial stress activates STING in Paneth cells and impairs intestinal defense

**DOI:** 10.64898/2026.12.02.770781

**Authors:** Xingchen Liu, Kangshu Lan, Lizhuang Han, Weiqi Zhang, Xiaojuan Guo, Kun Zhang, Yang Sun, Bo Jiang, Qin Zhang, Zhihua Liu

## Abstract

Paneth cells maintain intestinal homeostasis by secreting antimicrobial peptides and supporting the stem-cell niche; their dysfunction is linked to Crohn’s disease. Here we identify a mitochondrial stress–STING axis in Paneth cells that impairs these functions. Mouse and human single-cell analyses showed epithelial STING expression including Paneth cells, and immunostaining detected aberrant STING activation in Paneth cells from patients with Crohn’s disease but not controls. In organoids, STING activation impaired growth when EGF was limiting and selectively blocked IFN-γ-induced Paneth-cell degranulation. Paneth-cell-restricted constitutive STING caused progressive Paneth cell loss *in vivo*. During sleep deprivation, loss of Pink1-dependent mitophagy caused mitochondrial DNA accumulation, Paneth-cell STING activation, defective lysozyme deployment, bacterial translocation and epithelial apoptosis. Finally, STING inhibition or oral lysozyme supplementation reduced intestinal injury. These findings nominate Paneth-cell STING and antimicrobial effector restoration as candidate pathways in stress-associated intestinal disorders.

## Introduction

The intestinal epithelium constitutes the primary physical and immunological barrier against luminal microbes and antigens, with its integrity being paramount for systemic homeostasis.^1^ Among the specialized epithelial cells, Paneth cells, residing at the base of small intestinal crypts, serve as critical guardians of epithelial integrity and supporters of the intestinal stem cell (ISC) niche.^2^ They secrete an array of antimicrobial peptides (AMPs), including lysozyme, α-defensins and Reg3γ, which are essential for controlling the commensal microbiota and preventing bacterial invasion.^3–6^ Paneth cells also produce vital niche signals such as Wnt3a, EGF and Notch ligands (such as Dll1 and Dll4), which contribute to the maintenance and proliferation of ISCs.^7^ Notably, several genetic-ablation studies have shown that Paneth cells are not strictly required for ISC maintenance or epithelial renewal under steady-state conditions, owing to compensatory support from mesenchymal and alternative epithelial niche cells.^8–10^ Although Paneth cell loss can be compensated under steady-state conditions, this resilience is context dependent. Under stress conditions, particularly microbial challenge, Paneth cell depletion compromises antimicrobial containment, promotes bacterial translocation, and exacerbates mucosal injury.^11–13^ Accordingly, Paneth cell dysfunction is strongly implicated in the breakdown of intestinal barrier integrity and is considered a hallmark feature in the pathogenesis of Crohn’s disease (CD).^2,14^

The mechanisms underlying Paneth cell failure in CD are multifaceted. Genetic studies have identified multiple risk alleles affecting Paneth cell function and granule secretion.^15–18^ Beyond genetic predisposition, Paneth cells exhibit a peculiar susceptibility to mitochondrial dysfunction. Emerging evidence indicates that mitochondrial impairment could drive Paneth cell defects and contribute to ileitis, a characteristic lesion of CD.^19,20^ However, the precise molecular pathways linking mitochondrial damage to Paneth cell dysfunction remain incompletely defined.

Environmental and physiological stressors are known to exacerbate IBD. Notably, sleep disturbances are highly prevalent among IBD patients and correlate with increased disease activity and impaired mucosal healing.^21–23^ Experimentally, sleep deprivation (SD) robustly induces reactive oxygen species (ROS) generation and mitochondrial damage in the gastrointestinal tract, providing a model to study how such stressors disrupt epithelial homeostasis.^21,24–26^ Accumulation of damaged mitochondria could lead to cytosolic release of mitochondrial DNA (mtDNA), which acts as a potent ligand for the cGAS-STING signaling pathway, triggering inflammatory responses.^27^ A key defense mechanism against mitochondrial stress is mitophagy, largely mediated by PTEN-induced putative kinase (Pink1).^28^

The cGAS-STING pathway is a central cytosolic DNA sensor that, upon activation, drives production of type I interferon and proinflammatory cytokines.^29,30^ Its role in the intestine is context-dependent: it is involved in both maintaining epithelial barrier integrity and, under conditions of injury, exacerbating pathological inflammation.^31–34^ Despite its recognized functions in immune cells, whether STING operates within specific intestinal epithelial subsets and how it responds to endogenous mitochondrial stress remains largely unexplored.

In this study, we tested the hypothesis that mitochondrial stress-induced STING activation drives Paneth cell dysfunction and intestinal barrier breakdown. We show that the STING pathway is aberrantly activated in Paneth cells from CD patients, that pharmacologic activation of STING impairs the secretory and niche-supporting functions of Paneth cells. In a SD model, Pink1 deficiency causes STING activation in Paneth cells, leading to defective lysozyme secretion, bacterial translocation, and epithelial damage. Pharmacological STING inhibition or lysozyme supplementation rescued these phenotypes, indicating a critical role of STING activation in stress-associated intestinal disorders.

## Results

### Aberrant STING activation in Paneth cells from patients with CD

*Sting1* transcripts were enriched in transit-amplifying (TA) cells and Paneth cells in a published scRNA-seq dataset of mouse small intestinal epithelium (Fig. 1A). Immunostaining detected the presence of STING protein in Paneth cells of wild-type (WT) mice but not in *Sting1^gt/gt^* mice, which lack functional STING (Fig. 1B). Immunoblotting of isolated intestinal crypts further confirmed STING protein expression in the crypt compartment (Fig. 1C).

**Fig. 1.**
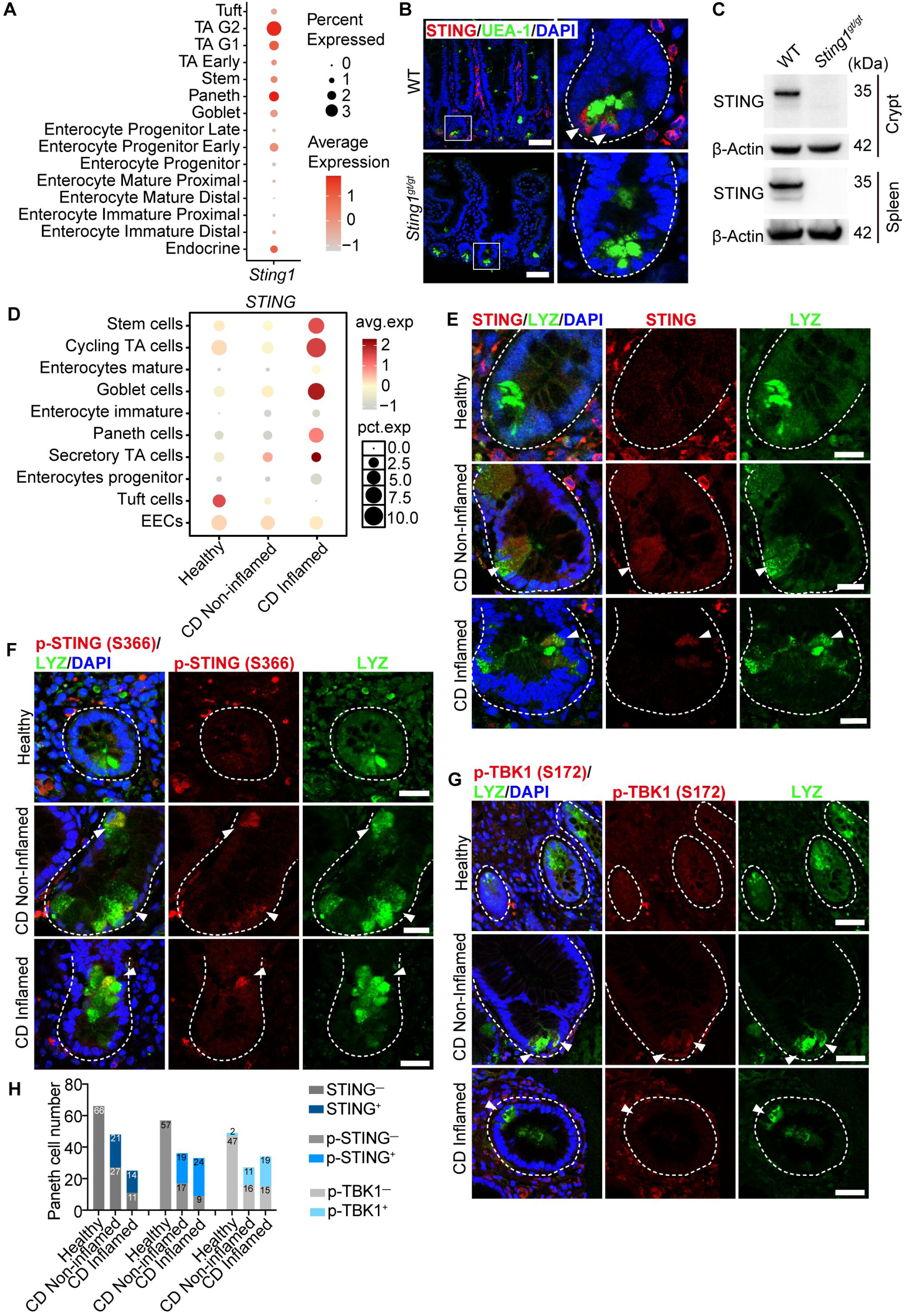
STING pathway markers are detectable in Paneth cells from patients with CD. (A) Dot plot illustrating the distribution of *Sting1* expression across mouse intestinal epithelial cell types from the publicly available scRNA-seq dataset GSE92332. (B) Representative immunofluorescence (IF) images of STING and UEA-1 in ileal tissues from WT and *Sting1^gt/gt^* mice. (C) Immunoblots of STING expression in intestinal crypts and spleen from WT and *Sting1^gt/gt^* mice. Actin was used as loading control. (D) Dot plot showing the expression profile of *STING* across intestinal epithelial cell subsets based on scRNA-seq data. Data were derived from SCP1884, a public dataset comparing samples from healthy controls (Healthy), non-inflamed regions of CD patients (CD Non-Inflamed), and inflamed regions of CD patients (CD Inflamed). (E) Representative IF images showing expression of STING and the Paneth cell-specific marker lysozyme (LYZ) in ileal/ileocecal tissue sections from healthy controls and CD patients. (F-G) Representative IF images of the co-localization of LYZ with p-STING (S366) (F) or p-TBK1 (S172) (G) in ileal/ileocecal tissues from healthy controls and CD patients. (H) Quantification of STING*^-^*/STING⁺, p-STING*^-^*/p-STING⁺, and p-TBK1*^-^*/p-TBK1⁺ Paneth cells in ileal or ileocecal biopsies from healthy controls (N=3) and patients with Crohn’s disease (CD) (N=3), including non-inflamed and inflamed tissue regions. Numbers above the bars indicate the number of Paneth cells analyzed for each measurement. Scale bars, 50 μm in (B); 20 μm in (E-G).

Given the established link between Paneth cell dysfunction and CD,^14^ we next investigated STING expression and activation in human intestinal tissues. Analysis of a human scRNA-seq dataset (SCP1884) revealed increased *STING* expression in epithelial populations, including Paneth cells, from inflamed CD tissues compared with non-inflamed CD tissues and healthy controls (Fig. 1D). In the same dataset, *STING* expression across immune-cell subsets was largely unchanged, except for a modest increase in CD4^+^ T cells from inflamed tissues (Supplementary Fig. 1), suggesting that epithelial cells account for most of the STING upregulation in CD mucosa.

Immunofluorescence (IF) staining of ileal or ileocecal biopsies detected STING protein expression in lysozyme-positive (Lyz^+^) Paneth cells from CD patients, whereas little or no signal was detected in healthy controls (Fig. 1E and H and Supplementary Fig. 2A). Moreover, phosphorylated STING (p-STING) and downstream phosphorylated TBK1 (p-TBK1) were virtually absent from Paneth cells in healthy mucosa but were readily detected in both inflamed and adjacent non-inflamed mucosa from patients with CD (Fig. 1F-H and Supplementary Fig. 2B-C). Together, these findings identify activation of the STING pathway in Paneth cells as a recurring feature of the CD specimens examined here.

### STING activation impairs Paneth cell secretion and causes progressive Paneth cell loss

We next asked whether STING activation compromises intestinal epithelial function. Intestinal organoids were cultured either in complete ENR medium containing EGF, Noggin and R-spondin 1, or in NR medium lacking exogenous EGF. Because Paneth cells provide signals that support intestinal stem cells (ISCs), including EGF, Wnt3, and Notch ligands,^7,35^ we first verified that untreated control organoids grew similarly in ENR and NR medium; thus, EGF withdrawal alone was not sufficient to impair growth under these conditions (Fig. 2A-B). We then treated organoids with one of three STING agonists, diABZI, 2’,3’-cGAMP or c-di-AMP. In ENR medium, STING activation did not measurably alter organoid growth or budding. By contrast, in NR medium all three agonists markedly suppressed organoid growth (Fig. 2A-B). Bulk RNA-seq analysis showed concordant reductions in ISC markers and Paneth-cell-derived niche factors (Fig. 2C), and GSEA confirmed suppression of stem-cell proliferation and of Wnt and Notch signaling programs (Fig. 2D).

**Fig. 2.**
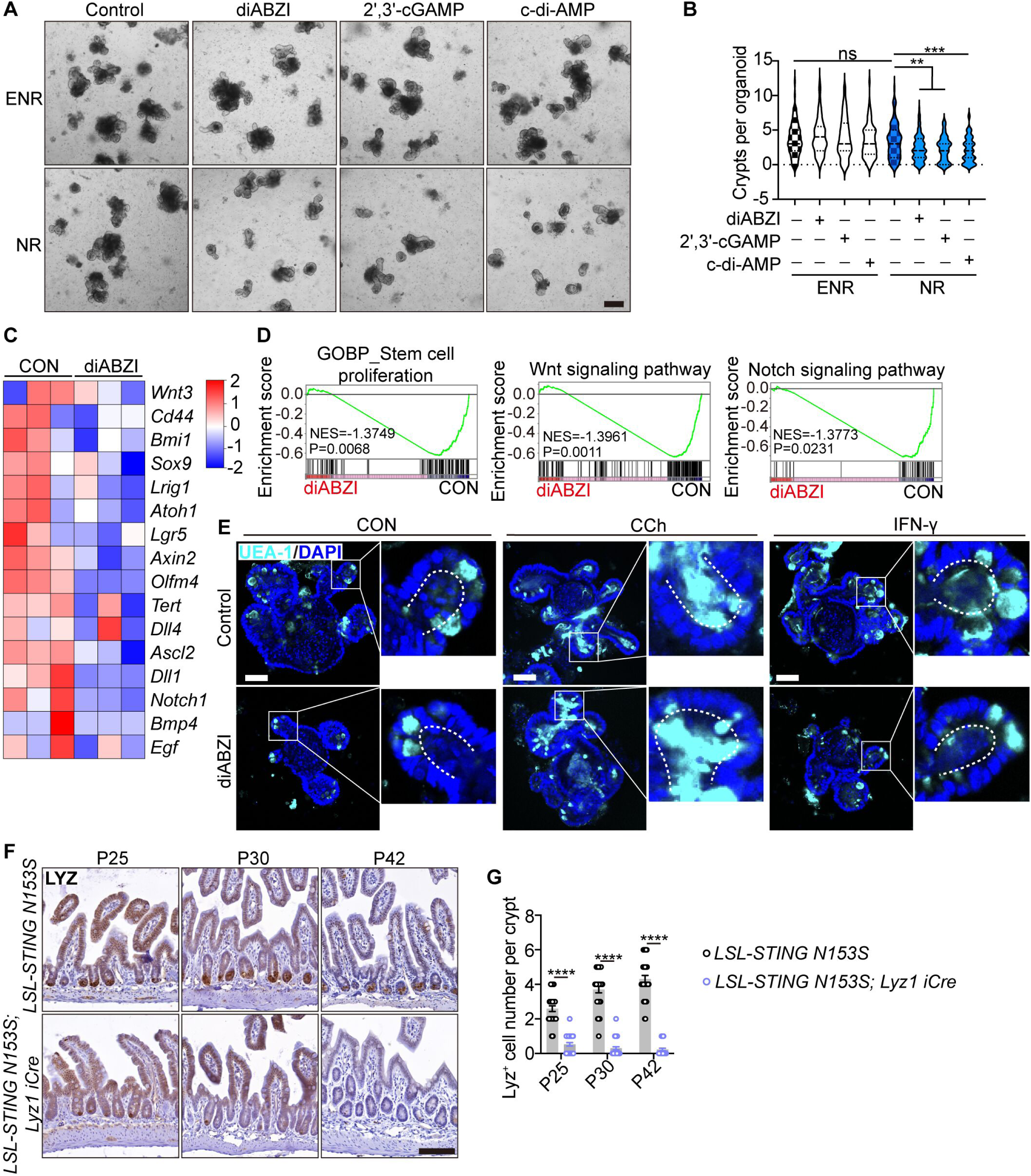
Activation of STING suppresses organoid growth, IFN-γ-induced Paneth cell degranulation, and Paneth cell maintenance. (A, B) Representative DIC images (A) and quantification of crypt number (B) of intestinal organoids derived from WT mice treated with the indicated STING agonists (diABZI, 2′,3′-cGAMP or c-di-AMP) in either full ENR medium (containing EGF) or NR medium (lacking EGF). (n=25-45 organoids/mouse, N=3 mice/group) (C) Heatmap displaying transcriptional changes in ISC-maintenance genes in organoids after 24 hours of diABZI (20 µM) treatment in NR medium. (N=3 mice/group) (D) GSEA plots. Compared with control organoids, STING activation significantly downregulates “stem cell proliferation”, “Wnt signaling pathway” and “Notch signaling pathway” in organoids. (E) Representative confocal images showing degranulation upon stimulation with CCh (25 µM) and IFN-γ (10 ng/ml) for 12 hours. UEA-1 staining indicates granular content within Paneth cells. (F) Representative lysozyme immunohistochemical (IHC) staining of the ileum from *LSL-STING N153S* and *LSL-STING N153S; Lyz1-iCre* mice at postnatal day 25 (P25), 30 (P30), and 42 (P42). (G) Quantification of lysozyme-positive Paneth cells per crypt (n=10-15 crypts/mouse, N=3 mice/group). DIC, Differential Interference Contrast. Scale bars, 200 μm in (A); 50 μm in (E); 100 μm in (F). Data in (B and G) are presented as mean ± s.e.m. Statistical significance was assessed using one-way ANOVA with the Dunnett correction for multiple tests in (B). P values were calculated with two-way ANOVA with the Bonferroni correction for multiple tests in (G). ns denotes not significant (P>0.05); ** P<0.01; *** P<0.001; **** P<0.0001.

We next examined the effects of STING activation on the secretory function of Paneth cells. Organoids were stimulated with carbamylcholine (CCh) to trigger cholinergic degranulation, or with interferon-γ (IFN-γ), a proinflammatory cytokine known to stimulate Paneth cell secretion.^36^ Paneth cell granules were visualized by staining with the lectin UEA-1 (Ulex europaeus agglutinin 1). While CCh triggered robust degranulation regardless of STING activation, IFN-γ–induced degranulation was markedly impaired in STING-activated organoids (Fig. 2E). These findings suggest that STING activation selectively impairs cytokine-induced Paneth cell secretion without causing a general defect in degranulation.

We next asked whether sustained Paneth cell-intrinsic STING activation affects Paneth cells *in vivo*. We crossed mice carrying a LoxP-Stop-LoxP–controlled *STING-N153S* knock-in allele (hereafter *LSL-STING N153S* mice) with *Lyz1-iCre* mice to induce constitutively active STING N153S in Lyz1-expressing Paneth cells. At postnatal day 25 (P25), *LSL-STING N153S; Lyz1-iCre* mice already exhibited a significant reduction in lysozyme-positive Paneth cells. The number of lysozyme-positive Paneth cells declined further at P30, and these cells were nearly absent by P42 (Fig. 2F-G). AB–PAS staining confirmed the progessive loss of Paneth cells in *LSL-STING N153S; Lyz1-iCre* mice (Supplementary Fig. 3A). Consistently, whole-mount staining showed reduced and disorganized LYZ and lectin-HPA signals in the intestinal lumen of *LSL-STING N153S; Lyz1-iCre* mice (Supplementary Fig. 3B). Despite this progressive Paneth cell loss, villus length, crypt depth, crypt density, epithelial proliferation, and apoptosis remained unchanged under steady-state conditions (Supplementary Fig. 3C-H), indicating that epithelial architecture and renewal are maintained by compensatory niche support when Paneth cells are lost gradually.

### Pink1-dependent mitophagy restrains SD-induced STING activation in Paneth cells

SD is a systemic stressor known to induce intestinal oxidative stress and injury.^25,37^ We therefore used the curling prevention by water (CPW) paradigm to investigate the intestinal mitochondrial response to SD *in vivo*. Consistent with previous reports, SD induced robust ROS accumulation in the intestine (Supplementary Fig. 4A-B). RNA-seq analysis of intestinal tissues from SD-treated WT mice revealed marked alterations in metabolic, innate immune, autophagy, and cell-cycle programs, with enrichment of lipid-metabolism and mitochondrial quality control (Fig. 3A). The mitophagy pathway was enriched after SD (Fig. 3B), and *Pink1* expression increased progressively with SD duration (Fig. 3C). These findings suggest that SD induces an adaptive mitochondrial quality-control response. In WT Paneth cells, SD induced colocalization of LC3B^+^ autophagosomes with mitochondria (TOMM20^+^), whereas this response was blunted in *Pink1*^−/−^ Paneth cells (Fig. 3D-E). Transmission electron microscopy (TEM) corroborated these findings: SD induced mitochondrion-containing autophagosomes in WT Paneth cells, whereas *Pink1^−/−^* Paneth cells accumulated swollen mitochondria with disrupted cristae that were not efficiently engulfed (Supplementary Fig. 4C). Accordingly, total mtDNA levels were markedly elevated in the intestines of SD-treated *Pink1^−/−^* mice (Fig. 3F).

**Fig. 3.**
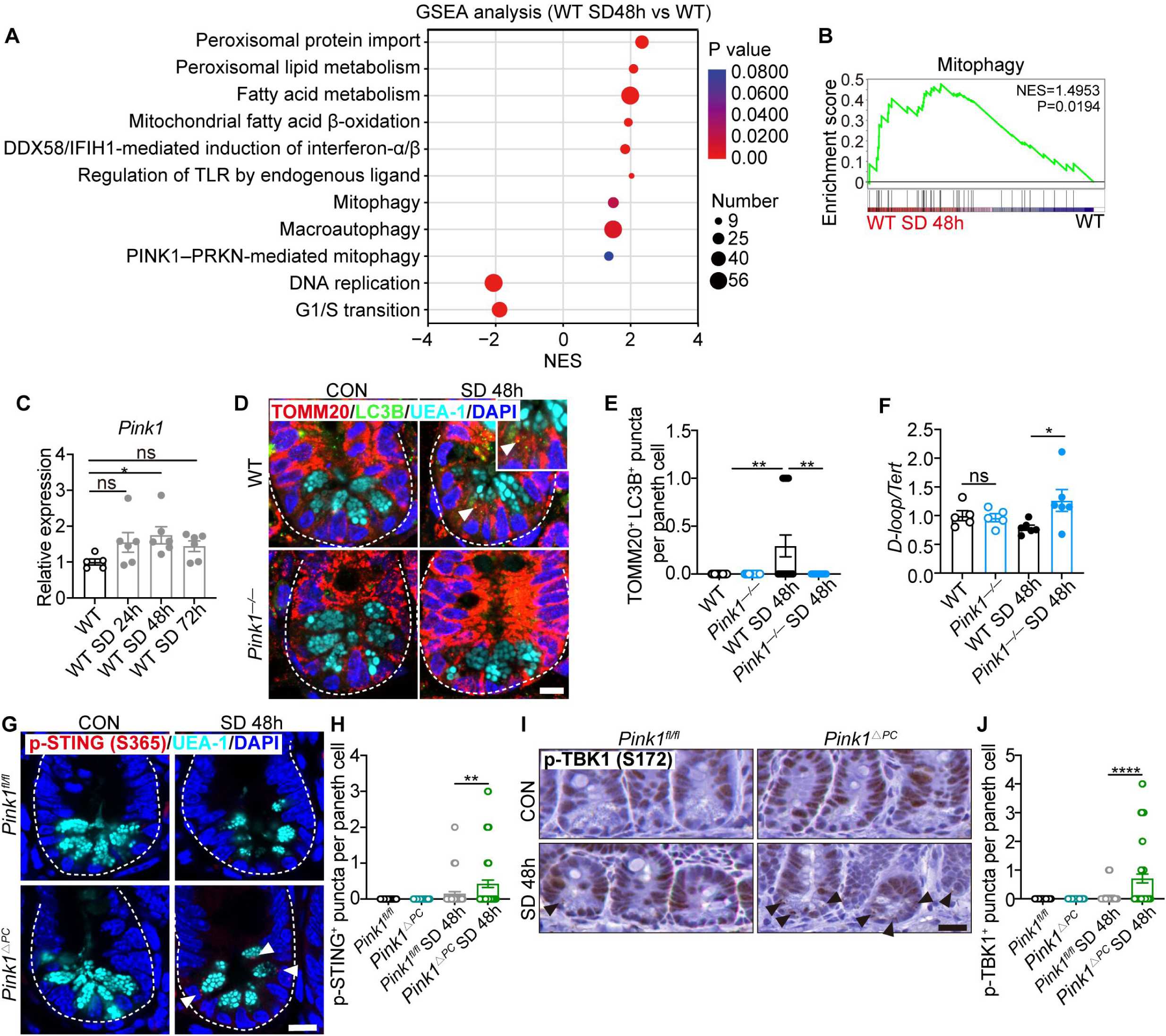
Pink1 deficiency impairs mitochondrial quality control and promotes STING signaling activation in Paneth cells during sleep deprivation. (A) Bubble plot showing selected Reactome pathways altered in intestinal tissues from WT mice after 48 hours of sleep deprivation (SD) relative to untreated WT controls, as determined by gene set enrichment analysis (GSEA). (N=6 mice/group) (B) GSEA enrichment plots comparing ileal transcriptomes of WT mice under basal conditions and after 48 hours of SD. “Mitophagy” pathways are enriched in the WT-SD mice. (C) qRT-PCR analysis of relative *Pink1* mRNA expression levels in ileum of WT mice under SD conditions. (N=5-6 mice/group) (D) Representative IF images showing co-localization of mitochondria (TOMM20) and autophagosomes (LC3B) in Paneth cells of WT and *Pink1*^-/-^ mice under basal conditions or following SD. White arrowhead indicate double-positive puncta (TOMM20⁺/LC3B⁺) representing mitophagy. (E) Quantification of TOMM20⁺LC3B⁺ puncta per Paneth cell in the groups shown in (D). (n=5-8 cells/mouse, N=3 mice/group) (F) Relative total intestinal mtDNA levels in ileal tissues from WT and *Pink1*^-/-^ mice under basal or SD conditions. Shown are the ratio of D-loop mtDNA to Tert nuclear DNA (N=5-6 mice/group). (G) Representative IF images of p-STING in Paneth cells of *Pink1*^fl/fl^ and *Pink1*^△PC^ mice under basal or SD conditions. White arrowheads indicate p-STING signals. (H) Quantification of p-STING⁺ puncta per Paneth cell in the groups shown in (G). (n=10-15 cells/mouse, N=5 mice/group) (I) Representative IF images of p-TBK1 in Paneth cells of *Pink1*^fl/fl^ and *Pink1*^△PC^ mice under basal or SD conditions. (J) Quantification of p-TBK1-positive puncta per Paneth cell in the groups shown in (I). (n=10-15 cells/mouse, N=5 mice/group) Scale bars, 10 μm in (D, G), 20 μm in (I). Data in (C, E, F, H, J) are presented as mean ± s.e.m. Statistical analyses in (C) were performed using one-way ANOVA for multiple tests. Data were analyzed by two-way ANOVA followed by Tukey’s multiple-comparisons test in (E, F, H, J). ns denotes not significant (P>0.05); * P<0.05; ** P<0.01; **** P<0.0001.

Because mtDNA released from damaged mitochondria could activate the cGAS–STING pathway, we suspected that Pink1-dependent mitophagy restrains STING activation in Paneth cells during SD. Consistent with this possibility, p-STING and p-TBK1 remained low in WT Paneth cellls during SD but increased markedly in *Pink1^−/−^* Paneth cells (Supplementary Fig. 4D-G).

To test whether Pink1 loss within the Paneth cells was sufficient to license STING activation during SD, we crossed *Pink1^fl/fl^* mice with *Lyz1-iCre* mice to generate *Pink1*^△PC^ mice. Under basal conditions, *Pink1*^△PC^ mice showed little p-STING or p-TBK1 signal, comparable to controls. After SD, however, p-STING and p-TBK1 increased markedly in *Pink1*^△PC^ mice relative to controls (Fig. 3G-J). These findings indicate that Pink1-dependent mitochondrial quality control restrains SD-induced STING activation in the Paneth cells.

### Paneth cell specific Pink1 deletion exacerbates intestinal injury during SD

We next evaluated whether Pink deficiency could aggravate intestinal injury during SD. After 48 h of SD, WT mice exhibited villus injury and crypt damage, and this injury was significantly more severe in *Pink1^-/-^* mice (Fig. 4A-B). In contrast, environmental-control mice housed in wet cages showed no comparable intestinal injury, indicating that the phenotype was attributable to SD rather than cage humidity or environmental exposure (Fig. 4A-B). Bulk RNA-seq and qPCR analyses of ileal tissue further showed that SD-treated *Pink1^-/-^* mice had reduced expression of ISC-associated genes and Paneth cell-derived niche factors compared with WT mice (Fig. 4C and Supplementary Fig. 5A). Expression of the epithelial junction-associated genes *Zo1* and *Ctnnb1* was also reduced in SD-treated *Pink1^-/-^* mice (Fig. 4D), consistent with disruption of epithelial barrier-associated programs. SD reduced the number of Ki67-positive cells per crypt in both genotypes, with a significantly greater reduction in *Pink1^-/-^* mice than in WT mice (Supplementary Fig. 5B-C). TUNEL staining showed that SD increased apoptotic cells along the epithelium in WT mice, whereas *Pink1^-/-^* mice exhibited a greater apoptotic burden with extension into the crypt region (Supplementary Fig. 5D-E). Co-staining with UEA-1 further confirmed cell death within the Paneth cell compartment of SD-treated *Pink1^-/-^* mice (Fig. 4E). This exacerbated intestinal injury in *Pink1^-/-^* mice was independent of heightened systemic inflammation, as SD-induced increases in circulating neutrophils, tissue injury and serum liver enzymes (ALT/AST) were comparable between WT and *Pink1^-/-^* mice (Supplementary Fig. 5F-I).

**Fig. 4.**
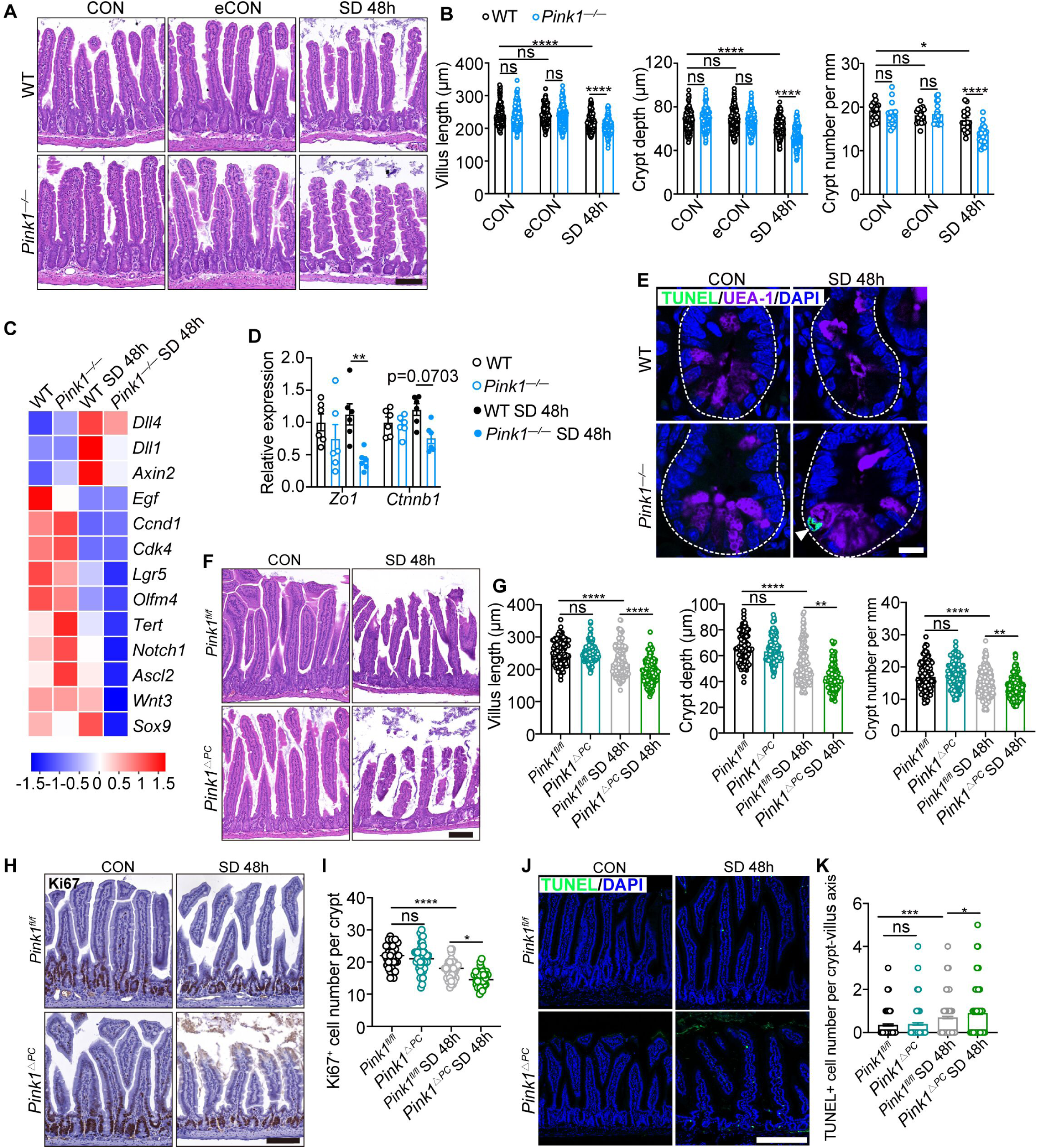
Pink1 deficiency exacerbates sleep deprivation-induced intestinal epithelial injury. (A) Representative images of H&E-stained sections of the small intestine of WT and *Pink1^-/-^* mice under basal (CON), environmental control (eCON) or SD conditions. (B) Quantification of villus length, crypt depth, and crypt number per millimeter in (A). (n=25-45 villi or crypts/mouse; 2-4 view/mouse for crypt density, N=5-6 mice/group) (C) Heatmap, based on bulk RNA-seq analysis, depicting the expression profiles of genes associated with ISC maintenance in ileal tissues from WT and *Pink1^-/-^* mice under SD conditions (mean of N=6 mice/group is shown). (D) Relative mRNA expression levels of genes encoding intestinal junction proteins in ileal tissues from WT and *Pink1^-/-^* mice under basal and SD conditions. Data were obtained by qRT-PCR (N=6 mice/group). (E) Representative images of TUNEL-positive Paneth cells in WT and *Pink1^-/-^* mice under basal and SD conditions. White arrowhead indicates a TUNEL⁺ Paneth cell. (F) Representative H&E-stained ileal sections from *Pink1^fl/fl^* and *Pink1*^△PC^ mice under control conditions or after SD. (G) Quantification of villus length, crypt depth, and crypt number per millimeter in (F). (n=15-30 villi or crypts/mouse; 20-45 view/mouse for crypt density, N=5-6 mice/group) (H-I) Representative Ki67 IHC staining and quantification of Ki67-positive cells per crypt in the *Pink1^fl/fl^* and *Pink1*^△PC^ mice. (n=5-10 crypts/mouse, N=5 mice/group) (J-K) Representative TUNEL staining and quantification of TUNEL-positive cells per crypt–villus axis in the same groups. (n=40-60 villus-crypt axis/mouse, N=5 mice/group) Scale bars, 100 μm in (A, F, H, J); 10 μm in (E). Means with bars indicating s.e.m are plotted, P values were calculated with two-way ANOVA with the Tukey’s multiple-comparisons tests in (B, D, G, I, K). ns indicates P>0.05; * P<0.05; ** P<0.01; *** P<0.001; **** P<0.0001.

We next assessed the contribution of Pink1 within Paneth cells. Under basal conditions, *Pink1* ^△^ ^PC^ mice and *Pink1^fl/fl^* littermate controls showed comparable intestinal architecture, crypt proliferation, and epithelial apoptosis (Fig. 4F-K). Following 48 h of SD, however, *Pink1*^△PC^ mice exhibited more severe villus and crypt injury, including reduced villus length, crypt depth, and crypt density (Fig. 4F-G). SD-induced loss of Ki67^+^ crypt cells was also greater in conditional-knockout mice (Fig. 4H-I), whereas TUNEL-positive cells per crypt-villus axis were increased (Fig. 4J-K). Together, these findings indicate that Pink1 deficiency sensitizes the intestinal epithelium to SD-induced injury and that Pink1 in the Paneth cells contributes to protection against crypt damage, impaired epithelial renewal, and apoptosis.

### Pink1 deficiency impairs lysozyme-mediated antimicrobial defense during SD

Given activated Sting observed in Paneth cells in SD *Pink1*^-/-^ mice, we next asked whether Pink1 deficiency impairs Paneth cell antimicrobial function. In WT mice, SD reduced crypt LYZ staining, whereas this reduction was attenuated in *Pink1*^-/-^ crypts (Fig. 5A-B). Western blotting confirmed this reduction in lysozyme protein levels in intestinal tissue from WT-SD mice; the change was absent in *Pink1*^-/-^ mice (Fig. 5C). Consistent with secretion-associated redistribution from tissue to lumen, SD increased luminal LYZ in WT but not *Pink1*^-/-^ mice (Fig. 5D), and mucus lysozyme activity was elevated in WT-SD mice but not in SD-treated *Pink1*^-/-^ mice (Fig. 5E). Thus, SD normally promotes lysozyme deployment from Paneth cells, and this response is defective when Pink1 is absent.

**Fig. 5.**
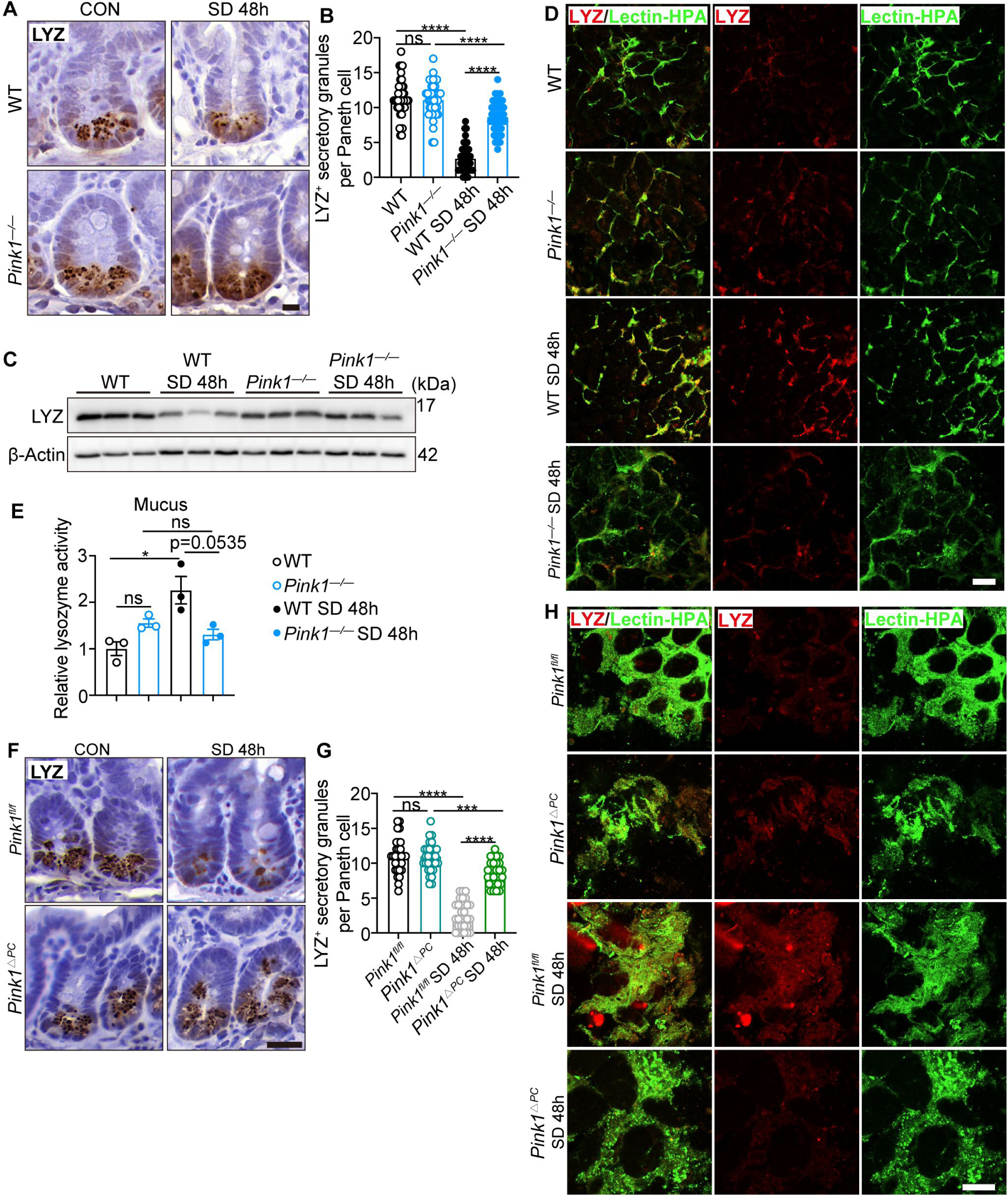
Pink1 deficiency impairs lysozyme deployment during sleep deprivation. (A) Representative images of lysozyme IHC staining in intestinal sections from WT and *Pink1^-/-^* mice under basal and SD conditions. (B) Quantification of LYZ⁺ secretory granules per Paneth cell in the groups shown in (A). (n=5-8 cells/mouse, N=6 mice/group) (C) Immunoblots showing the level of lysozyme protein in isolated intestinal crypts from WT and *Pink1^-/-^* mice under basal and SD conditions (N=3 mice/group). (D) Whole-mount images of ileal mucosal surfaces from WT and *Pink1^-/-^* mice under basal and SD conditions, co-stained with lectin-HPA and lysozyme. (E) Lysozyme enzymatic activity in the intestinal mucus from WT and *Pink1^-/-^* mice under basal or SD conditions (N=3 mice/group). (F) Representative images of lysozyme IHC staining in intestinal sections from *Pink1^fl/fl^* and *Pink1*^△PC^ mice under basal and SD conditions. (G) Quantification of LYZ⁺ secretory granules per Paneth cell in the groups shown in (F). (n=5-8 cells/mouse, N=5 mice/group) (H) Whole-mount images of ileal mucosal surfaces from *Pink1^fl/fl^* and *Pink1*^△PC^ mice under basal and SD conditions, co-stained with lectin-HPA and an antibody against lysozyme. Scale bars, 10 μm in (A); 100 μm in (D); 20 μm in (F); 50 μm in (H). Data are expressed as mean ± s.e.m. Statistical significance was determined by two-way ANOVA with the Tukey’s multiple-comparisons tests (B, E, G). ns indicates P*>*0.05; * P<0.05; *** P<0.001; **** P<0.0001.

We next asked whether impaired SD-induced lysozyme deployment observed in *Pink1*^-/-^ mice reflects a Paneth cell–intrinsic requirement for Pink1. After SD, *Pink1*^△PC^ mice showed altered LYZ staining compared with *Pink1*^fl/fl^ controls (Fig. 5F-G), and whole-mount LYZ/lectin-HPA imaging showed loss of the SD-associated redistribution of lysozyme across the ileal mucosal surface (Fig. 5H). These findings indicate that Paneth cell-intrinsic Pink1 is required for appropriate lysozyme deployment during SD.

We next tested whether lysozyme deficiency itself sensitizes the intestine to SD-induced injury. *Lyz1^-/-^* mice developed severe crypt and villus damage comparable to that in *Pink1^-/-^* mice (Fig. 6A-B), without exacerbating systemic inflammation (Supplementary Fig. 6). Fluorescence *in situ* hybridization (FISH) with a universal bacterial probe EUB338 revealed abundant intraepithelial bacterial signals in SD-treated *Lyz1^-/-^* and *Pink1^-/-^* mice, accompanied by increased epithelial apoptosis (Fig. 6C-F and Supplementary Fig. 7A). Intraepithelial bacterial signals were also detected after SD in *Pink1*^△^ ^PC^ mice (Supplementary Fig. 7B). Together with the increased TUNEL signal in the *Pink1*^△PC^ mice (Fig. 4J-K), these data link Paneth cell–intrinsic Pink1 loss to failure of the antimicrobial barrier. Finally, oral lysozyme supplementation during SD reduced both intraepithelial bacterial signals and epithelial apoptosis in *Pink1^-/-^* mice (Fig. 6G-J).

**Fig. 6.**
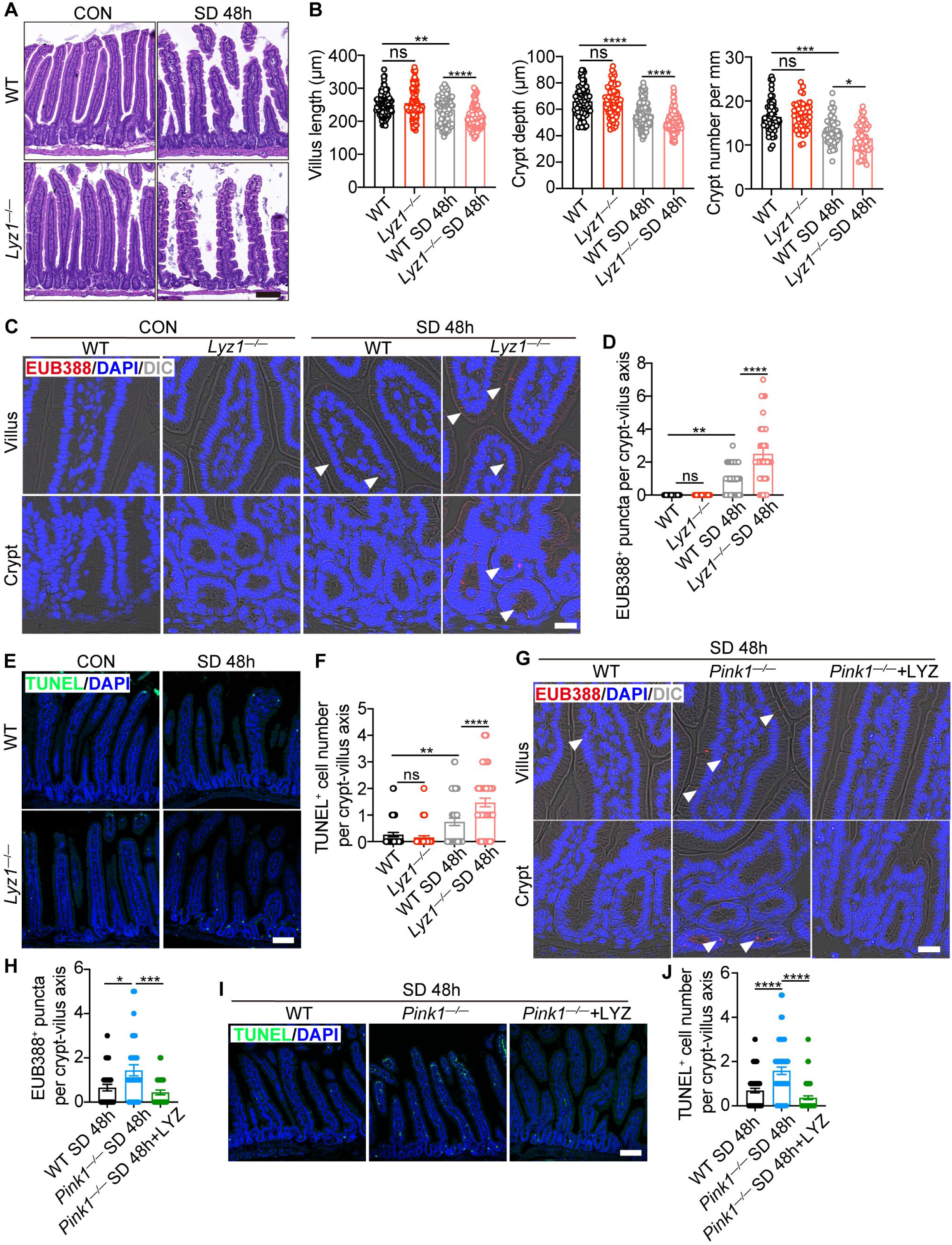
Lysozyme deficiency aggravates intestinal injury, whereas lysozyme supplementation reduces intraepithelial bacterial signals and epithelial apoptosis during SD. (A) Representative images of H&E-stained small intestine sections and quantification of crypt density in WT and *Lyz1^-/-^* mice under basal and SD conditions. (B) Quantification of villus length, crypt depth, and crypt number per millimeter in (A). (n=20-30 villi or crypts/mouse; 10-15 view/mouse for crypt density, N=4-5 mice/group) (C) Representative fluorescence images of intestinal tissue from WT and *Lyz1^-/-^* mice under basal and SD conditions. FISH was performed using the universal bacterial probe EUB338 to detect bacterial invasion. White arrowheads indicate EUB338 signals. (D) Quantification of intraepithelial EUB338-positive puncta per crypt–villus axis in the groups shown in (C). (n=6-8 villus-crypt axis/mouse, N=4-5 mice/group) (E-F) Representative IF images of TUNEL staining and quantification of TUNEL⁺ cells per crypt-villus axis in intestine from WT and *Lyz1^-/-^* mice under basal and SD conditions. (n=8-15 villus-crypt axis/mouse, N=4-5 mice/group) (G) Representative fluorescence images of intestinal tissue sections from WT and *Pink1^-/-^* mice under SD, with or without lysozyme supplementation. Bacterial invasion was detected by FISH using the universal bacterial probe EUB338 (white arrowheads). (H) Quantification of intraepithelial EUB338-positive puncta per crypt–villus axis in the groups shown in (G). (n=6-8 villus-crypt axis/mouse, N=5 mice/group) (I-J) Representative IF images of TUNEL staining and quantification of TUNEL⁺ cells per crypt-villus axis in intestine from WT and *Pink1^-/-^* mice under SD, with or without lysozyme supplementation. (n=10-12 villus-crypt axis/mouse, N=5 mice/group) DIC, differential interference contrast. Scale bars, 100 μm in (A); 20 μm in (C, G); 50 μm in (E, I). Data are expressed as mean ± s.e.m. Statistical significance was determined by two-way ANOVA with the Tukey’s multiple-comparisons tests in (B, D, F, H, J). ns indicates P*>*0.05; * P<0.05; ** P<0.01; *** P<0.001; **** P<0.0001.

### STING inhibition alleviates intestinal injury and restores lysozyme secretion during SD

To test whether STING activation contributes to SD-induced pathology, we treated *Pink1^-/-^* mice with the STING inhibitor H-151 during SD. H-151 treatment improved villus and crypt architecture (Fig. 7A-B), restored the granular lysozyme staining pattern in Paneth cells (Fig. 7C-D), and normalized luminal lysozyme levels (Fig. 7E). H-151 treatment also markedly reduced intraepithelial bacterial signals and epithelial apoptosis in SD-challenged *Pink1^-/-^* mice (Fig. 7F-I). These results support STING signaling contribute to mitochondrial stress-induced Paneth cell dysfunction and barrier injury in *Pink1^-/-^* mice.

**Fig. 7.**
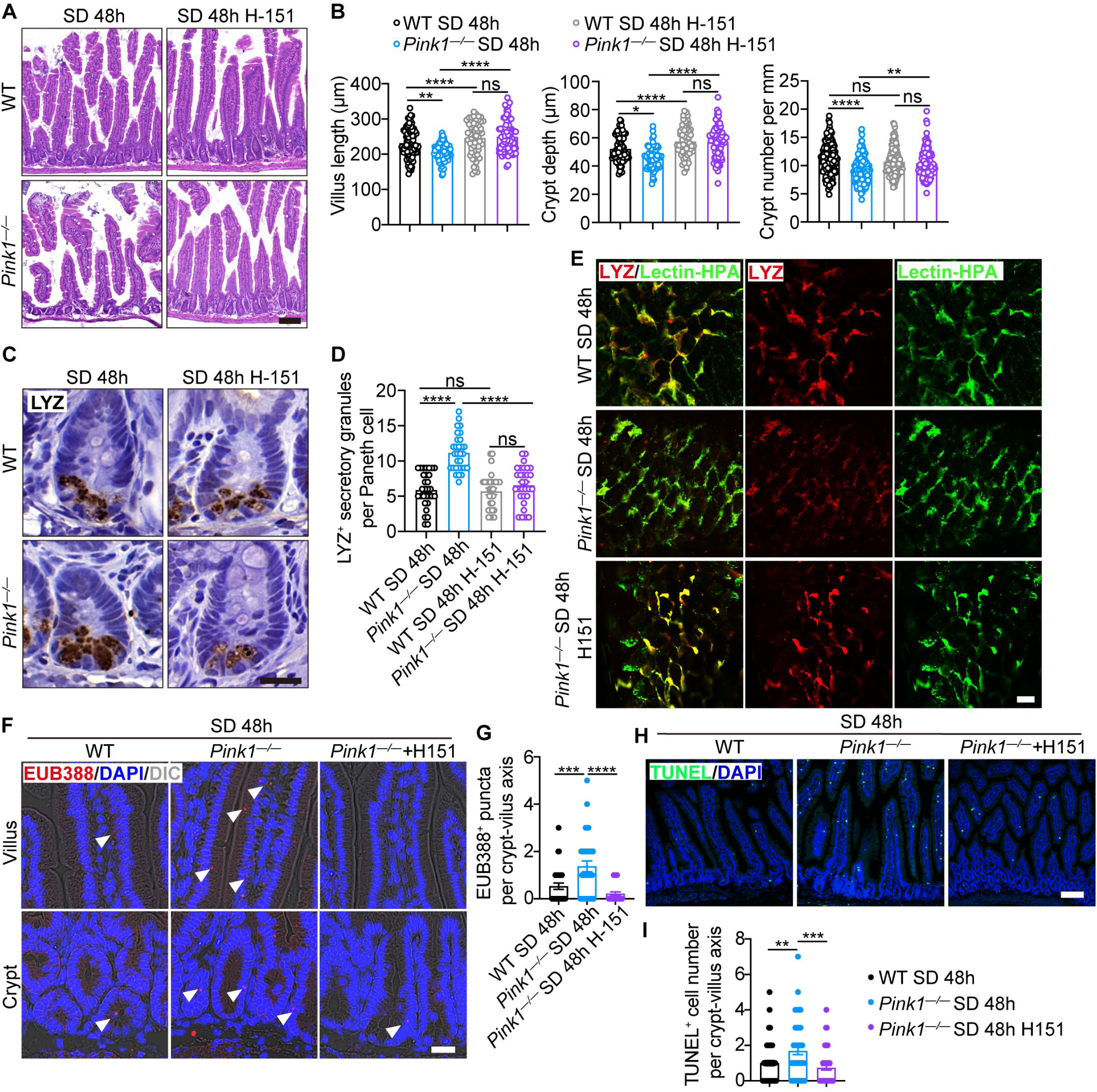
STING inhibition alleviates intestinal injury and improves lysozyme secretion in *Pink1^-/-^* mice during sleep deprivation. (A) H&E-staining and crypt density analysis of small intestinal sections from WT and *Pink1*^-/-^ mice treated with or without the STING inhibitor H-151 during SD. (B) Quantification of villus length, crypt depth, and crypt number per millimeter in (A). (n=10-20 villi or crypts/mouse; 10-15 view/mouse for crypt density, N=5 mice/group) (C) Representative images of lysozyme IHC staining in intestinal tissue of WT and *Pink1*^-/-^ mice treated with or without H-151 under SD. (D) Quantification of LYZ⁺ secretory granules per Paneth cell in the groups shown in (C). (n=5-8 cells/mouse, N=5 mice/group) (E) Whole-mount images of ileal mucosal surfaces from WT and *Pink1*^-/-^ mice treated with or without H-151 under SD. Samples are co-stained with lectin-HPA and an anti-lysozyme antibody. (F) Representative fluorescence images from FISH using the universal bacterial probe EUB338 in intestine from WT and *Pink1*^-/-^ mice treated with or without H-151 under SD. White arrowheads indicate EUB338 signals. (G) Quantification of intraepithelial EUB338-positive puncta per crypt–villus axis in the groups shown in (F). (n=6-8 villus-crypt axis/mouse, N=5 mice/group) (H-I) Representative images of TUNEL staining (H) and quantification (I) of TUNEL⁺ cells per crypt-villus axis in intestine from WT and *Pink1*^-/-^ mice treated with or without H-151 under SD. (n=10-15 villus-crypt axis/mouse, N=5 mice/group) DIC, differential interference contrast. Scale bars, 100 μm in (A, E); 20 μm in (C, F); 50 μm in (H). Data are expressed as mean ± s.e.m. Statistical significance was determined by two-way ANOVA with the Tukey’s multiple-comparisons tests in (B, D, G, I). ns indicates no significant difference (P>0.05); * P<0.05; ** P<0.01; *** P<0.001; ****, P<0.0001.

## Discussion

This study positions Paneth cells as a vulnerability point of the small-intestinal barrier: when mitochondrial quality control fails, mitochondrial stress triggers STING-dependent loss of antimicrobial output and stem-cell support. The detection of activated STING in Paneth cells from patients with CD motivated a physiological test of this axis; combining Paneth-cell-restricted Pink1 deletion with SD recapitulated STING activation *in vivo* and revealed defective lysozyme deployment and niche signaling. These data support a threshold model in which mitochondrial surveillance preserves Paneth-cell function, whereas sustained STING signaling exposes and amplifies a latent epithelial defect.

Our findings are consistent with the view that intestinal STING is highly context dependent. Basal epithelial interferon signaling can support tight-junction formation,^38^ and STING has been linked to intestinal homeostasis and antimicrobial programs,^31,32^ whereas excessive or accumulated STING signaling exacerbates experimental colitis and inflammatory damage.^33,34^ The present work refines this context dependence by identifying unchecked STING activation in Paneth cells could be consequential.

Our data help define the boundary between tolerated mitochondrial stress and Paneth-cell failure. Firtst, while basal signaling STING activation may reinforce epithelial defenses,^32,33^ sustained STING activation in granule-rich Paneth cells may engage inflammatory, senescence or cell-death programs that are incompatible with secretory function. Second, our findings reconcile the dispensability of Paneth cells at steady state with their importance under challenge. Stromal and alternative epithelial niches can compensate for Paneth-cell loss during homeostasis,^8–10^ yet Paneth-cell failure becomes catastrophic under microbial or environmental pressure.^11–13^ Consistent with this compensatory logic, chronic STING-N153S activation depleted lysozyme-positive Paneth cells without altering baseline architecture, whereas Pink1 deficiency greatly exacerbated intestinal injury upon oxidative and microbial pressure during SD. Third, although prolonged SD can drive systemic cytokine-storm-like physiology,^25^ the exacerbated intestinal phenotype in Pink1-deficient mice was not explained by greater circulating neutrophilia, liver-enzyme release or splenic injury. This suggests that local epithelial failure, rather than systemic inflammation alone, can dominate the intestinal phenotype when mitochondrial surveillance fails.

Our findings also yielded some unexpected observations: static lysozyme staining can be misleading, molecular Paneth-cell activation can precede visible inflammation, and STING toxicity can remain hidden until niche support becomes limiting. Our findings also reveal unexpected features of Paneth-cell failure that are not captured by static histology or overt inflammation. In WT mice, SD reduced crypt lysozyme staining while increasing luminal lysozyme and mucus enzymatic activity, consistent with secretion-associated redistribution. In Pink1-deficient mice, crypt lysozyme was retained rather than appropriately deployed, luminal lysozyme failed to rise and mucus activity did not increase. Thus, a low tissue signal cannot be equated with dysfunction, nor can preserved intracellular staining be equated with protection; the decisive parameter is stimulus-coupled deployment. Second, p-STING and p-TBK1 were in morphologically non-inflamed Crohn’s mucosa, echoing reports that Paneth-cell stress can precede overt inflammation in genetically susceptible hosts^39^ and supports the idea that molecular Paneth-cell lesions may mark early or propagating disease states rather than merely reflect downstream inflammation.^40^ Finally, the synthetic interaction between STING activation and EGF limitation in organoids was unexpected: STING agonists were tolerated in complete ENR medium but suppressed growth only when exogenous EGF was withdrawn. One interpretation is that exogenous EGF masks the loss of Paneth-cell-derived niche support; when that mask is removed, repression of Egf, Wnt3 and Dll1 becomes limiting.

Together, these data support a threshold model of mitochondrial stress–induced STING activation in Paneth cells. Under ordinary conditions, Pink1-dependent mitophagy clears damaged mitochondria and limits cytosolic mtDNA availability,^27^ thereby keeping Paneth-cell STING below a pathogenic threshold. That Pink1 loss is tolerated at steady state suggests the existence of compensatory buffers, potentially including antioxidant defenses, mitochondrial biogenesis, Parkin-independent mitophagy or other quality-control pathways, that prevent damaged mitochondria from crossing the threshold for STING engagement. SD imposes mitochondrial oxidative stress^24–26,37^ and induces an adaptive mitophagy program; we speculate that this stress consumes or overwhelms the compensatory reserve, such that damaged mitochondria accumulate, mtDNA rises and STING signaling is engaged in Paneth cells when Pink1 is absent. Activated STING then disrupts both arms of Paneth-cell function: it selectively uncouples IFN-γ-driven antimicrobial secretion,^36^ while repressing stem-cell-supporting programs. Because epithelial renewal can be compensated at steady state,^8–10^ this lesion remains clinically silent until a superimposed challenge converts defective secretion and niche support into bacterial invasion and apoptosis. We used lysozyme as a representative Paneth-cell AMP and functional readout; rescue by oral lysozyme in *Pink1^-/-^* mice does not establish lysozyme as the sole protective effector AMP, because STING activation may also impair α-defensins, Reg3γ and other secreted antimicrobial factors that were not measured here.

Our findings therefore have implications for intestinal disease biology and therapy. First, it provides a molecular bridge between two epidemiologic observations that are usually treated separately: sleep disturbance predicts IBD activity,^21–23^ and mitochondrial dysfunction associates with Paneth-cell defects and CD recurrence.^19,20^ Second, it has translational implications in both directions. Systemic STING agonism, now being explored for cancer immunotherapy,^41^ could be hazardous in hosts with compromised epithelial mitochondrial quality control; conversely, epithelium-restricted STING inhibition, enhancement of mitophagy or reinforcement of downstream antimicrobial effectors may be more rational than broad immune suppression in stress-associated flares.

This study has limitations that bear on interpretation. The human cohort was small, and the scRNA-seq analyses were based on public datasets; larger clinical cohorts are needed to determine how common Paneth-cell STING activation is across CD locations, activities and treatments. The causal chain from mtDNA to STING remains inferred: we measured total mtDNA and pathway phosphorylation but did not directly quantify cytosolic mtDNA or cGAMP in Paneth cells, owing to the limited material obtainable from this rare epithelial subset. Finally, H-151 rescue is pharmacologic and may have systemic or off-target effects, granule secretion and Paneth-cell death remain temporally entangled during SD, and we focused on lysozyme without measuring the broader defensin and Reg3γ repertoire. Future work should define whether STING activation kills Paneth cells directly, reprograms them into a low-secretory state, or both. In conclusion, our data delineate a mitochondrial stress–STING pathway in Paneth cells that links a commonplace physiological stressor to antimicrobial failure and barrier breakdown. They nominate Paneth-cell STING signaling as candidate mechanistic nodes in stress-associated intestinal disorders, while underscoring that any translational intervention must respect the narrow therapeutic window created by STING’s dual homeostatic and pathogenic roles.

### Human study

A total of six individuals were recruited for this study, including three healthy controls and three patients with CD. The healthy controls had no history of IBD, infectious colitis or colon cancer. CD was confirmed by established clinical, endoscopic and histologic criteria, and active inflammation was assessed by the endoscopist at sampling. Biopsies were obtained during endoscopy, employing biopsy forceps used in standard care. The presence or absence of mucosal inflammation was determined by visual inspection by the endoscopist at the time of sampling. Patients or members of the public were not involved in the design, conduct, reporting, or dissemination plans of this research. All patients provided written informed consent for participation in this study. The study was approved by the Ethics Committee of the First Affiliated Hospital of Kunming Medical University (reference number: 2023-L-35-1) and Beijing Tsinghua Changgung Hospital (reference number: 25636-4-01). All procedures involving human tissue were conducted in accordance with the Declaration of Helsinki and relevant institutional and national ethical guidelines.

### Mice

STING^gt/gt^ mice were obtained from Prof. Hang Yin (Tsinghua University)^42^, and *Pink1*^−/−^ mice (on a C57BL/6J background) were obtained from Prof. Yonghui Zhang (Tsinghua University). *Lyz1*^−/−^ mice were originally described in prior studies.^16,43^ *Pink1*^fl/fl^ mice were obtained from Dr. Wei Zhang (Second Affiliated Hospital, School of Medicine, Zhejiang University), and *Lyz1-iCre* mice were obtained from Prof. Yeguang Chen (Tsinghua University). *Pink1*^fl/fl^ mice were crossed with *Lyz1-iCre* mice to generate *Pink1*^△PC^ conditional-knockout mice and *Pink1*^fl/fl^ littermate controls.

*LSL-STING N153S* mice were generated by Shanghai Model Organisms Center, Inc. (Shanghai, China) using CRISPR/Cas9-mediated genome editing. Briefly, sgRNA targeting the mouse Rosa26 locus, a donor vector containing the CAG-loxP-STOP-loxP-Kozak-mouse Sting1 N153S-WPRE-pA cassette, and Cas9 mRNA were coinjected into fertilized C57BL/6J eggs. F0 founder mice were identified by PCR and sequencing and crossed with WT C57BL/6J mice to generate F1 offspring. Germline transmission and correct integration at both the 5′ and 3′ junctions were confirmed by PCR and sequencing. *LSL-STING N153S* mice were subsequently crossed with *Lyz1-iCre* mice to induce expression of constitutively active STING-N153S in the Lyz1-expressing Paneth cell lineage. Cre-negative littermates carrying the conditional allele were used as controls.

Unless otherwise specified, mice used in all experiments were age- and sex-matched, and between 2 and 5 months old. All mice were maintained under specific pathogen-free (SPF) conditions. They were housed at 2-6 animals per cage in the barrier facility of Tsinghua University (accredited by the Association for Assessment and Accreditation of Laboratory Animal Care), under a 12 h light/12 h dark cycle, with *ad libitum* access to standard chow and water, at a controlled temperature of 23 ± 2 °C. All mice were fed a regular diet. All animal experimental procedures were performed in accordance with the animal protocol (24-LZH-1) approved by the Institutional Animal Care and Use Committee (IACUC) of Tsinghua University.

Sex- and age-matched WT and *Pink1*^−/−^ mice were administered with recombinant lysozyme (100 mg/kg; Sigma-Aldrich) or PBS by oral gavage every 24 hours during SD. WT and *Pink1*^−/−^ mice received daily intraperitoneal injections of H-151 (8 mg/kg body weight) for five consecutive days prior to sleep deprivation, and injections were continued daily throughout the sleep deprivation period.

### Curling Prevention by Water (CPW) paradigm

SD was performed using the curling prevention by water paradigm as described.^25^ Briefly, mice were housed individually in standard home cages with food provided in an attached trough and water supplied via a bottle. For acclimation, each mouse was kept under standard bedding conditions for at least 48 hours (control, Con). For the SD group, a layer of room temperature distilled water (∼ 8-mm-deep) was added to the home cage, sufficient to wet the cage floor but shallow enough that mice could still stand. An environmental control (eCon) group was also included to control for increased humidity and environmental stress without inducing SD. The same setup was used except that a 10 cm culture dish filled with distilled water was placed in the cage and covered with wet gauze, positioned opposite the food trough. This allowed mice to rest on the moist gauze surface without being immersed in water. Mice were transferred into the water-covered home cage at ZT0. For prolonged SD, the water in the cage was replaced every 24 hours to maintain a clean environment. During SD, some mice exhibited signs of severe exhaustion, including loss of balance, minimal response to gentle touch, and hypothermia. In accordance with animal welfare guidelines and veterinary assessment, mice showing such pre-terminal signs were humanely euthanized.

### Mouse intestinal organoid culture

Mouse intestinal organoid culture has been described in a previous report.^44^ Small intestines were dissected, opened longitudinally, and washed with cold PBS. The tissue was cut into approximately 5 mm pieces and washed again with cold PBS to remove luminal contents, and then incubated in PBS containing 2 mM EDTA for 30 min on ice to dissociate the epithelial layer. After EDTA treatment, tissue fragments were vigorously resuspended with cold PBS. The supernatant, containing villus fragments, was discarded. The remaining tissues were resuspended in PBS. Following another round of vigorous shaking, the supernatant was enriched for crypts. This fraction was passed through a 70 μm cell strainer to remove residual villus debris. The isolated crypts were then centrifuged at 200×g for 5 min to separate intact crypts from single cells. The final pellet consisted of highly purified intestinal crypts, which were used for organoid culture. Pelleted crypts (∼500) were then mixed with 50 μl Matrigel and plated in 24-well plates. After Matrigel polymerization at 37 °C, 500 μl ENR growth medium was added to each well. ENR medium was based on Advanced DMEM/F12 (Gibco) supplemented with L-glutamine, 1% Penicillin-Streptomycin, 10 μM HEPES, 1 μM N-acetyl-l-cysteine (Sigma Aldrich), N2 supplement (1:100), B27 supplement (1:50), and ENR factors (50 ng/ml EGF, 250 ng/ml R-spondin 1 and 100 ng/ml Noggin). NR medium was prepared in the same way as ENR medium, except that EGF was omitted. Culture medium was refreshed every 3-4 days.

For STING agonist treatment, organoids were treated with the STING agonists diABZI (20 μM), 2′,3′-cGAMP (20 μM), or c-di-AMP (20 μM) in either ENR or NR medium. Organoids were then stimulated for another 12 hours with recombinant murine IFN-γ (10 ng/mL) or carbamylcholine (CCh, 25 μM).

### Immunofluorescence staining of cultured organoids

Immunofluorescence staining of organoids was performed as previously described.^16^ Organoids grown on glass coverslips were washed once with PBS and fixed with ice-cold 4% paraformaldehyde (PFA) in PBS for 15 minutes. After fixation, samples were washed three times with PBS. Organoids were then permeabilized and blocked in antibody dilution buffer (PBS supplemented with 5% goat serum and 0.1% saponin) for 30 minutes at room temperature (RT). Samples were incubated with primary antibodies at 4 °C overnight, followed by incubation with secondary antibodies for 2 hours at RT. Organoids were washed three times with PBS containing 0.1% Tween-20 after each incubation. Coverslips were counterstained with DAPI and mounted in Fluoromount-G (SouthernBiotech). Confocal images were acquired using a laser scanning confocal microscope (Nikon A1 HD25).

### Hematoxylin & eosin staining

Tissues from euthanized mice were collected and fixed in 4% paraformaldehyde (PFA) at 4 °C overnight. Fixed tissues were processed for paraffin embedding, and 6 μm thick sections were cut, mounted on positively charged glass slides, and dewaxed. Sections were then stained with hematoxylin (Sigma-Aldrich) and eosin (ZSGB-BIO) following standard protocols, and then mounted for imaging. Images were acquired using a 3DHISTECH Pannoramic SCAN II digital slide scanner (3DHISTECH, Budapest, Hungary).

### Immunohistochemical (IHC) staining of tissue sections

Paraffin-embedded tissue sections (6 μm) from 4% PFA-fixed samples were mounted on positively charged glass slides, and dewaxed. Antigen retrieval was carried out by boiling the slides in 0.01 M sodium citrate buffer (pH 6.0) for 30 minutes, cooling to RT and washing with PBS. IHC staining was performed using an UltraSensitive™ S-P Kit (Maixin Bio, China) according to the manufacturer’s instructions. Slides were first incubated with hydrogen peroxide for 10 minutes to block endogenous peroxidase activity and then blocked with normal serum for 10 minutes at RT. Sections were subsequently incubated with a primary antibody overnight at 4 °C, followed by a biotinylated secondary antibody for 10 minutes and streptavidin peroxidase for another 10 minutes at RT. Between each incubation step, slides were washed three times with PBS. Immunoreactivity was visualized using diaminobenzidine (DAB) as the chromogen. When appropriate brown staining developed, slides were rinsed, counterstained with hematoxylin and mounted. Images were acquired using a 3DHISTECH Pannoramic SCAN II digital slide scanner (3DHISTECH, Budapest, Hungary).

### Immunofluorescence (IF) staining of tissue sections

Formalin-fixed, paraffin-embedded tissues were used for IF staining as previously described.^16^ Briefly, paraffin-embedded tissue blocks from 4% PFA-fixed samples were sectioned at 6 μm thickness, mounted on positively charged glass slides, and dewaxed. Antigen retrieval was performed by heating the slides in 0.01 M sodium citrate buffer (pH 6.0) for 30 minutes using a boiling steamer. Sections were blocked with 5% bovine serum albumin (BSA) for 30 minutes at RT, followed by sequential incubation with primary antibodies overnight at 4 °C and secondary antibodies for 2 hours at RT. Nuclei were counterstained with DAPI (Novon), and slides were mounted with Fluoromount-G (SouthernBiotech). Confocal images were acquired using a laser scanning confocal microscope (Nikon A1 HD25).

### Whole-mount immunofluorescence staining

Ileal segments were opened longitudinally after removal of adherent adipose tissue and fixed in 4% PFA at RT for 1 hour. Tissues were then rinsed three times with PBS (5 minutes each) and incubated with primary antibodies at RT for 2 hours. Following a PBS wash, samples were incubated with Alexa Fluor–conjugated secondary antibodies and FITC-labeled lectin-*Helix pomatia* agglutinin (HPA) (Thermo Fisher) for 2 hours at RT. After final rinses in PBS, tissues were mounted on glass slides and imaged using a Nikon A1 HD25 laser scanning confocal microscope.

### TUNEL staining

Apoptotic cells were detected using the DeadEnd^TM^ Fluorometric TUNEL System kit (Promega), following the manufacturer’s protocol. Briefly, deparaffinized and rehydrated sections were fixed in 4% methanol-free formaldehyde solution in PBS for 15 min, then incubated with 100 μl of 20 μg/ml proteinase K for 10 min at RT for permeabilization. Slides were post-fixed in 4% methanol-free formaldehyde solution in PBS for 5 min, then incubated with equilibration buffer for 10 min at RT. The slides were then incubated with 50 μl rTdT enzyme working solution (45 μl equilibration buffer, 5 μl nucleotide mix, 1 μl rTdT enzyme) at 37 °C for 1 hour in the dark. Finally, slides were immersed in 2×SSC (saline sodium citrate) for 15 min at RT, washed with PBS, counterstained with DAPI, and mounted. Images were acquired using a Nikon A1 HD25 confocal microscope.

### Measurement of ROS in mouse small intestine

ROS detection by dihydroethidium (DHE) staining was performed as previously described.^24^ Control and SD mice were sacrificed 2 days after the onset of SD. Small intestines were collected and placed in cold PBS. Tissues were then embedded in OCT compound (Tissue-Tek) and snap-frozen on dry ice. Cryosections (30 μm) were prepared using a Leica cryostat within 6 hours of dissection. Sections were mounted on glass microscope slides and incubated with 10 μM dihydroethidium (DHE, Sigma-Aldrich) for 30 minutes at 37 °C in the dark. After incubation, slides were washed three times with PBS and mounted with DAPI Fluoromount-G (SouthernBiotech), and imaged immediately using a confocal microscope (Nikon A1 HD25).

### RNA extraction and RT-qPCR

Total RNA was extracted from organoid or isolated ileum tissues using TRIzol reagent (Invitrogen) according to the manufacturer’s instructions for subsequent bulk RNA sequencing and RT-qPCR analysis. cDNA was synthesized using a PrimeScript RT reagent kit (Takara). Quantitative PCR was performed in triplicate with SYBR Green Master Mix (Takara) on an ABI QuantStudio 6 real-time PCR system. The thermal cycling program was: 50 °C for 2 min, 95 °C for 10 min, followed by 40 cycles of 95 °C for 15 s and 60 °C for 1 min. The specificity of the PCR products was verified by melting curve analysis. Relative mRNA expression levels were normalized to mouse β-actin, and relative mRNA abundance was calculated using the ΔCt method. Primer sequences used for quantitative PCR are listed in Supplementary Table 1.

### Measurement of total mtDNA

mtDNA measurement was performed as previously described.^45^ Total DNA was extracted from ileum tissues using the TIANamp Genomic DNA Kit (Qiagen) according to the manufacturer’s instructions. mtDNA levels were quantified by RT-qPCR using primer sets targeting the mitochondrial D-loop region. Nuclear genes encoding telomerase reverse transcriptase (Tert) were used for normalization. Relative mtDNA abundance was calculated by comparing the mtDNA amplification to nuclear (n) DNA amplification, thus estimating the mtDNA-to-nDNA ratio per sample.

### Western blotting

Spleen and isolated intestinal crypts were homogenized in RIPA lysis buffer (150 mM NaCl, 1% NP-40, 0.5% sodium deoxycholate, 0.1% SDS, 50 mM Tris-HCl pH 8.0, 5 mM EDTA pH 8.0, and 0.5 mM dithiothreitol) supplemented with protease inhibitor cocktail and 10 mM PMSF. Lysates were incubated on ice for 30 minutes and then centrifuged at 12,000 rpm for 10 minutes at 4 °C. The supernatants were collected, mixed with 5× SDS-PAGE loading buffer, and denatured by heating at 95 °C for 10 minutes. Protein samples were separated on a 5-20% SDS-PAGE gel and transferred onto a 0.22 μm PVDF membrane (Millipore). Membranes were blocked for 1 hour at RT in PBST with 5% BSA. The membrane was then incubated with primary antibodies overnight at 4 °C, followed by HRP-conjugated secondary antibodies for 1 hour at RT. Protein bands were visualized using enhanced chemiluminescence (ECL) detection reagent (Thermo Fisher Scientific).

### Electron microscopic analysis of small intestine

Small intestine was dissected from euthanized mice, washed with cold PBS, and fixed in 0.1 M sodium phosphate buffer (pH 7.2) containing 2.5% glutaraldehyde and 2% PFA at 4 °C overnight. Tissues were then dehydrated through a graded ethanol series, then infiltrated and embedded using an epoxy embedding kit (SPI Supplies). Ultrathin sections were prepared with a Leica EM UC6 ultramicrotome, post-stained with uranyl acetate and lead citrate, then examined under a HITACHI HT7800 transmission electron microscope operated at 80 kV. Digital images were acquired at the indicated magnifications.

### Lysozyme enzymatic activity assay

Lysozyme activity in intestinal mucus was quantified using a commercial Lysozyme Activity Assay Kit (Sigma Aldrich) according to the manufacturer’s instructions. Briefly, freshly small intestines were collected from euthanized mice. The mucus layer was gently scraped from the mucosal surface. The mucus was homogenized in ice-cold 0.9% saline, then centrifuged at 12,000 g for 15 minutes at 4 °C. The supernatants were used for enzymatic assays. Lysozyme activity was determined spectrophotometrically at 450 nm by monitoring the lysis rate of *Micrococcus lysodeikticus* cells.

### Fluorescence *in situ* hybridization (FISH)

Intestinal tissues were collected, fixed in methanol-Carnoy’s solution (60% methanol, 30% chloroform, and 10% glacial acetic acid) for 4 hours at RT. After fixation, tissues were washed twice in methanol (30 min each), twice in absolute ethanol (20 min each), and twice in xylene (15 min each) before paraffin embedding. Embedded tissues were sectioned at 4 μm thickness. For FISH, sections were dewaxed, rehydrated, and air-dried. Hybridization was performed with 0.5 μg of a fluorescently labeled probe (Cy3-labeled 16S rRNA probe EUB338, 5’-GCTGCCTCCCGTAGGAGT-3’) in 50 μL hybridization buffer (20 mM Tris-HCl, pH 7.4, 0.9 M NaCl, 0.1% SDS, and 20% formamide) at 50 °C for 3 hours in a humidified chamber. Following hybridization, slides were washed in prewarmed FISH washing buffer (20 mM Tris-HCl, pH 7.4, 0.9 M NaCl) at 50 °C for 15 minutes, followed by PBS washes (three times, 10 minutes each). Finally, sections were mounted with DAPI Fluoromount-G (SouthernBiotech). Sections from each independent experiment were imaged immediately using a Nikon A1 HD25 laser scanning confocal microscope.

### Measurement of serum ALT and AST

Serum was collected via orbital-sinus blood sampling from anaesthetized mice. Serum alanine aminotransferase (ALT) and aspartate aminotransferase (AST) concentrations were measured using the Alanine Aminotransferase (ALT/GPT) Activity Assay Kit (Elabscience) and Aspartate Aminotransferase (AST/GOT) Activity Assay Kit (Elabscience) according to the manufacturer’s instructions.

### Flow cytometric analysis

Blood samples were drawn from anesthetized mice via orbital-sinus puncture and collected into EDTA-coated tubes. Erythrocytes were lysed with 1×RBC lysis buffer (eBioscience) for 10 minutes at RT. The remaining leukocytes were resuspended and stained with fluorochrome-conjugated antibodies for 30 minutes at 4 °C in the dark. After washing, cells were analyzed on a BD LSRFortessa flow cytometer (BD Biosciences). The antibody panel included: PerCP/Cyanine5.5 anti-mouse CD45, Brilliant Violet 605 anti-mouse CD4, PE/Cyanine7 anti-mouse CD8a, PE anti-mouse CD11b, APC anti-mouse CD115, and FITC anti-mouse Ly6G. Lymphoid and myeloid cell populations were quantified as the percentage of total CD45^+^ live leukocytes.

### RNA-seq analysis

Total RNA was extracted from mouse small intestine tissues or cultured intestinal organoids using TRIzol reagent (Invitrogen) according to the manufacturer’s instructions. RNA quality was assessed using an Agilent 5300 Bioanalyzer, and concentration was determined with a NanoDrop 2000 spectrophotometer (Thermo Fisher Scientific). RNA-seq libraries were prepared using the Illumina® Stranded mRNA Prep Ligation Kit (Illumina, San Diego, CA). Libraries were quantified using a Qubit 4.0 fluorometer (Thermo Fisher Scientific) and sequenced on an Illumina NovaSeq X Plus platform (PE150) using a NovaSeq Reagent Kit. Raw reads were processed and aligned to the mouse reference genome (GRCm39). Gene expression levels were quantified using RSEM to obtain raw read counts and transcripts per million (TPM). Differentially expressed genes (DEGs) were identified using DESeq2 based on raw counts. Bioinformatic analyses were performed using the Majorbio Cloud Platform (https://cloud.majorbio.com/). Bulk RNA-seq data have been deposited at the NCBI Gene Expression Omnibus (GEO) database under accession number GSE318314.

### Public scRNA-seq data acquisition and analysis

The human scRNA-seq dataset (SCP1884) reported in this study was obtained from the Broad Single Cell Portal and analyzed using a modified workflow as previously described.^46^ Raw count matrices were used for downstream analyses.

For mouse gut epithelial cells, raw scRNA-seq data (GSE92332) were downloaded from the Gene Expression Omnibus (GEO) database. This dataset comprised 7,216 single epithelial cells from the small intestine of Mus musculus across six biological replicates.^47^

Data processing and analysis were performed using the R package Seurat (v4.3.2). Low-quality cells were filtered out, and doublets were removed using DoubletFinder (v2.0.3). The data were then normalized and scaled, followed by principal component analysis (PCA) for dimensionality reduction. Uniform Manifold Approximation and Projection (UMAP) was applied for visualization and clustering. Cell types were annotated based on canonical marker genes. Differentially expressed genes (DEGs) were identified using the FindMarkers function in Seurat.

### Reagents and antibodies

The following reagents were used in this study: N2 supplement (17502048, Thermo Fisher Scientific), B27 supplement (17504044, Thermo Fisher Scientific), EGF (315-09, PeproTech), R-spondin 1 (315-32, PeproTech), Noggin (250-38, PeproTech), diABZI STING agonist-1 (HY-112921A, MCE), 2′,3′-cGAMP (HY-100564, MCE), c-di-AMP disodium (HY-12326A, MCE), IFN-γ (315-05-20UG, PeproTech), CCh (C4382, Sigma-Aldrich), Dihydroethidium (DHE, HY-D0079, MCE), H-151 (HY-112693, MCE), Lysozyme (L1667, Sigma-Aldrich).

The following antibodies were used in this study: STING (13647, D2P2F, CST), LYZ (110207-M095, #095, Sino Biological), LYZ (617544, Zenbio), p-STING Ser366 (50907, E9A9K, CST), p-TBK1 Ser172 (5483, D52C2, CST), TOMM20 (ab78547, Abcam), LC3B (sc-376404, G-9, Santa Cruz), p-STING Ser365 (62912, D1C4T, CST), Ulex Europaeus Agglutinin I (UEA-1, DL-1068-1, Vector Laboratories), Lectin HPA From Helix pomatia (edible snail)-Alexa Fluor™ 488 Conjugate (L11271, Thermo Fisher), PerCP/Cyanine5.5 anti-CD45 (157207, S18009F, Biolegend), Brilliant Violet 605 anti-CD4 (100548, RM4-5, Biolegend), PE/Cyanine7 anti-CD8a (100721, 53-6.7, Biolegend), PE anti-CD11b (101207, M1/70, Biolegend), FITC anti-Ly6G (127605, 1A8, Biolegend), APC anti-mouse CD115 (135510, AFS98, Biolegend), Goat anti-Mouse IgG (H+L) Highly Cross-Adsorbed Secondary Antibody, Alexa Fluor™ 488 (A-11029, Thermo Fisher), Donkey anti-Rabbit IgG (H+L) Highly Cross-Adsorbed Secondary Antibody, Alexa Fluor™ 555 (A-31572, Thermo Fisher), Beta-Actin-HRP (700068, Zenbio), Goat Anti-Rabbit IgG H&L-HRP (511203, Zenbio).

### Histology and image quantification

For quantitative histology, villus length, crypt depth, and crypt density were measured from well-oriented ileal sections by investigators blinded to genotype and treatment. For immunofluorescence and FISH analyses, at least three non-overlapping fields were imaged per mouse. Images were acquired as single optical sections using identical laser, gain, and offset settings within each experiment. Image quantification was performed using ImageJ/Fiji. The numbers of mice and sampling units analyzed for each experiment are specified in the corresponding figure legends.

## Statistical analysis

Data are presented as mean ± s.e.m. unless otherwise indicated. Statistical analyses were performed using GraphPad Prism version 10.4.2. For comparisons between two groups, the unpaired two-tailed Student’s t-test was used. For comparisons among more than two groups, one-way or two-way ANOVA was applied to evaluate the effects of independent variables on experimental outcomes. P values less than 0.05 were considered statistically significant and are indicated in the figures as follows: * P<0.05, ** P<0.01, *** P<0.001, **** P<0.0001. Nonsignificant differences are denoted as ns.

## Acknowledgments

We thank Center of Biomedical Analysis of Tsinghua University for their technical services.

## Author contributions

**Xingchen Liu:** Supervision, Methodology, Investigation, Conceptualization, Writing–review & editing, Writing–original draft. **Kangshu Lan:** Methodology, Investigation, Writing–review & editing. **Lizhuang Han:** Methodology, Investigation, Writing–review & editing. **Weiqi Zhang:** Investigation, Writing–review & editing. **Xiaojuan Guo:** Investigation, Writing–review & editing. **Kun Zhang:** Investigation, Writing–review & editing. **Yang Sun:** Supervision, Writing–review & editing. **Bo Jiang:** Supervision, Writing–review & editing. **Qin Zhang:** Supervision, Funding acquisition, Writing–review & editing. **and Zhihua Liu:** Supervision, Project administration, Funding acquisition, Conceptualization, Writing–review & editing, Writing–original draft.

## Data, code, and materials availability

All data needed to evaluate the conclusions in the paper are present in the paper and/or the Supplementary Materials. Bulk RNA-seq data have been deposited at the NCBI Gene Expression Omnibus (GEO) database under accession number GSE318314. scRNA sequencing data can be accessed from the NCBI database, GEO accession no. GSE92332. Human RNA sequencing data reported in this paper are available at the Broad Single Cell Portal (SCP1884). All the data, codes and materials in this study are available from the corresponding authors upon reasonable request.

